# Psilocybin dose and musical expertise differentially shape spontaneous musical improvisation

**DOI:** 10.64898/2026.12.18.775297

**Authors:** Stephanie Muller, Federico Cavanna, Laura de la Fuente, Nicolás Bruno, Tomás Ariel D’Amelio, Carla Pallavicini, Enzo Tagliazucchi

## Abstract

Psychedelics profoundly alter the perception and appreciation of music, yet their effects on musical production remain poorly understood. Using a semi-naturalistic experimental design, we investigated how two doses of psilocybin-containing mushrooms influenced spontaneous musical improvisation in 21 participants with and without prior musical training. Participants improvised on a MIDI keyboard, allowing us to quantify temporal and structural features of their performances. The higher dose increased mean note duration, whereas musical training was associated with differences in melodic structure and performance technique. Principal component analysis identified two dimensions broadly reflecting melodic organization and execution technique, and rhythmic flexibility, which were differentially sensitive to musical training and psychedelic dose, respectively. Computational modeling revealed that musical expertise was associated with higher information content in melodic sequences, whereas the higher dose increased the information content and predictive entropy of note durations. Together, these findings suggest that psilocybin-containing mushrooms influence the temporal organization of spontaneous musical behavior, while melodic structure is more strongly associated with prior musical expertise. More broadly, our results illustrate how semi-naturalistic experiments can provide quantitative insights into the effects of psychedelics on complex, self-generated behavior.

## Introduction

Across cultures and throughout history, psychedelic experiences have been closely intertwined with artistic expression (Krippner, 2017). This relationship is particularly evident in the visual arts, where the striking perceptual alterations induced by psychedelics have been associated with traditions of visionary art and, more recently, the emergence of psychedelic art in Western societies (Cook, 2014). However, the influence of psychedelics on artistic expression extends beyond their immediate perceptual effects, encompassing changes in the cognitive and behavioral processes involved in artistic creation (Krippner, 1985; Girn et al., 2020; Du et al., 2025; Attig & Krippner, 2025). Music provides a particularly relevant example of this broader relationship, as psychedelics may influence not only the subjective experience of listening, but also the temporal, structural, and creative processes underlying musical production (Jerotic et al., 2024).

The relationship between psychedelics and music is bidirectional. On the one hand, psychedelics profoundly alter the perception and appreciation of music, enhancing aesthetic pleasure, emotional responses, and feelings of immersion or absorption (Kaelen et al., 2015; Barrett et al., 2018). On the other hand, music is a central component of the *setting* of a psychedelic experience, comprising the contextual factors that shape its subjective unfolding (Carhart-Harris et al., 2018; Golden et al., 2022; Stoliker et al., 2026). Previous studies have shown that music can facilitate emotional processing, meaning-making, and mental imagery during psychedelic experiences (Barrett et al., 2017; Kaelen et al., 2015, 2016), with potential implications for their subsequent integration (O’Callaghan et al., 2020). These findings have motivated the use of music as an important component of psychedelic-assisted therapeutic interventions (Barrett et al., 2018). However, while the influence of psychedelics on music perception has attracted increasing scientific attention, considerably less is known about their effects on musical production.

Accounts of twentieth-century popular music abound with anecdotes of musicians using psychedelics to facilitate composition, improvisation, and creative exploration (Echard, 2017; Jerotic et al., 2024). Whereas these accounts remain largely anecdotal, experimental investigations of psychedelics and artistic production date back to the late 1950s, when visual artists were asked to draw or paint before and during the acute effects of LSD or psilocybin. These studies documented changes in artistic style (Janiger & de Rios, 1989), including a shift toward abstraction (Volmat & Robert, 1960). However, while these early investigations provided qualitative insights into psychedelic-induced changes in visual art, comparable empirical research on musical production remains scarce. In particular, it remains unclear whether psychedelics influence musical production primarily by altering the perceptual and motor processes involved in performance, or whether they also affect higher-order cognitive processes governing the generation and organization of musical ideas. Distinguishing between these possibilities is important for understanding how altered states of consciousness modulate complex, structured creative behaviors.

One potential mechanism for this modulation involves psychedelic-induced alterations in temporal perception and sensorimotor coordination. Psychedelics can affect the perception of durations ranging from milliseconds to several seconds (Jiang et al., 2025), a capacity known as *interval timing*. This capacity is essential for the temporal organization of behavior, including the synchronization and sequencing of movements during musical performance (Vuust et al., 2014; Iversen & Balasubramaniam, 2016). Previous evidence suggests that psychedelics can alter interval timing and the subjective passage of time, with some findings also indicating a slowing of preferred rhythmic tapping (Wittmann et al., 2007; Yanakieva et al., 2019; Scholle et al., 2026). Such alterations could influence the temporal characteristics of musical production, including performance tempo and the spacing of successive musical events (Drake & Bertrand, 2001). Importantly, these effects could emerge independently of changes in the cognitive processes underlying musical creativity.

A second, potentially complementary mechanism concerns the influence of psychedelics on the generative processes underlying musical improvisation and composition. Theoretical accounts of psychedelic action, including the entropic brain hypothesis (Carhart-Harris et al., 2014; Carhart-Harris, 2018) and the REBUS model (Carhart-Harris & Friston, 2019), propose that these substances increase the diversity of neural activity and relax the influence of high-level prior beliefs on cognition and perception. By weakening established constraints on cognitive dynamics, psychedelics may facilitate the exploration of a broader range of mental states and associations, potentially influencing complex activities such as problem-solving and artistic creation (Carhart-Harris, 2026). In musical production, this relaxation of constraints could manifest as changes in the organization and predictability of musical sequences, including the selection and succession of notes, chords, and silences. Such changes can be investigated using information-theoretic measures, which quantify statistical regularities and uncertainty in sequences of musical events, and may provide a quantitative signature of changes in the processes governing spontaneous musical generation (Abdallah & Plumbley, 2009; Pearce, 2015).

Investigating these potential mechanisms presents important methodological challenges. First, musical creativity and improvisation are complex behaviors strongly influenced by contextual factors, including motivation, familiarity, and the subjective experience of the performance environment (Schiavio & Benedek, 2020). Highly constrained laboratory tasks may therefore fail to capture aspects of musical behavior that emerge spontaneously during psychedelic experiences. Naturalistic or semi-naturalistic approaches offer a potential solution by allowing participants to engage in relatively unconstrained musical activity while enabling minimally invasive, quantitative measurements (Carvalho et al., 2025). Musical improvisation is particularly well suited to this purpose, as it involves the real-time generation of structured behavioral sequences without requiring the reproduction of predetermined musical material.

A second challenge lies in distinguishing alterations in musical organization from more general effects on perception and motor performance. Musical expertise offers a potentially informative dimension for addressing this problem. Prior musical training shapes both sensorimotor abilities and the learned cognitive structures that support musical generation, providing individuals with a repertoire of skills and constraints that guide improvisation (Chen et al., 2008; Repp, 2010; Karpati et al., 2016). Comparing participants with different levels of musical training may therefore help determine whether psychedelic-induced changes in musical production occur at the motor level, thus being broadly shared across individuals, or on the cognitive and behavioral resources acquired through musical experience. In particular, interactions between psychedelic dose and musical expertise may provide insight into the extent to which altered musical sequences reflect changes in higher-order generative processes, rather than nonspecific disruptions of performance.

Here, we conducted a first quantitative investigation of the effects of psychedelics on spontaneous musical production. We adopted a semi-naturalistic observational design comparing two doses of psilocybin-containing mushrooms (0.5 g and 3 g) in participants with and without prior musical training, with both participants and researchers blind to the administered dose. Approximately four hours after ingestion, when subjective effects had passed their peak but were still significantly elevated relative to the low dose, participants completed a 10-minute improvisation session using a MIDI keyboard. We extracted detailed information from the resulting keypress sequences and computed a range of quantitative descriptors characterizing the temporal and structural properties of musical production. We then applied dimensionality reduction to identify interpretable dimensions of variation in these descriptors and examined their relationship with psychedelic dose and musical expertise. We also used a computational model of musical expectation to estimate the predictability of melodic and rhythmic sequences. Together, these analyses allowed us to investigate how psychedelics influence both the temporal execution and the sequential organization of spontaneously generated music.

Due to the lack of previous empirical research, our study was primarily exploratory. Nevertheless, existing evidence and theoretical accounts motivated several non-preregistered predictions. First, we expected psychedelic dose and musical expertise to influence distinct aspects of musical production, reflected in the latent structure of musical descriptors. Specifically, based on previous findings concerning psychedelic alterations of temporal perception, we predicted that the higher dose would be associated with slower musical performance across all participants (Wittmann et al., 2007; Yanakieva et al., 2019; Scholle et al., 2026). Second, we expected participants with prior musical training to generate sequences with greater informational complexity, reflecting their ability to explore a broader range of musical possibilities (Abdallah & Plumbley, 2009). Finally, drawing on theoretical accounts of psychedelic-induced relaxation of cognitive constraints, we predicted that the higher dose would amplify these differences, particularly among musically trained participants (Carhart-Harris, 2026; Carhart-Harris & Friston, 2019).

## Methods

### Participants

Twenty-three participants (four females, 31 ± 4 years) with prior experience with serotonergic psychedelics (15 ± 13 previous experiences, 3.1 ± 2.4 of them considered challenging [mean ± STD]) were recruited through word of mouth and social media advertising. Recruitment and screening procedures are described in detail in previous reports from this study (Muller et al., 2025a, 2025b); the main inclusion and exclusion criteria are summarized below.

To evaluate the influence of prior expertise on performance and behavioral metrics, the study groups were structured to explicitly contrast participants with and without musical training. At recruitment, participants who reported any prior musical training were assigned to the trained group (hereafter, musicians; *n* = 13), and those who reported none were assigned to the untrained group (hereafter, non-musicians; *n* = 10). Two participants were excluded from the analyses: one musician did not complete the high-dose session (no adverse effects were reported), and one non-musician did not follow the task instructions. The final sample therefore comprised 21 participants (musicians, *n* = 12; non-musicians, *n* = 9). To characterize the musical background of musicians, participants subsequently completed the items of the Ollen Musical Sophistication Index (Ollen, 2006). All musicians included in the final sample (*n* = 12; age range 27–38 years) reported sustained musical activity, defined as at least three consecutive years of regular lessons or daily practice, starting at a median age of 14 years (IQR 9.5–18). Five had undertaken university-level music training, and eight had composed music, six of whom had had their pieces performed publicly.

This study was conducted in accordance with the Declaration of Helsinki and approved by the Research Ethics Committee at the Universidad Abierta Interamericana (Buenos Aires, Argentina), protocol number 0-1068. All participants gave written informed consent and received no financial compensation for their participation in the experiment. All data were collected in a naturalistic setting (a house) rather than in a laboratory. The researchers did not provide or administer psilocybin to the participants, nor did they instruct them in any way concerning drug use.

### Inclusion and exclusion criteria

To minimize the risk of adverse psychological reactions and ensure familiarity with the nature of the effects, participants were required to have at least two prior experiences with a dose equal to or exceeding the highest dose used in this study (Pallavicini et al., 2021; Lewis-Healey et al., 2026), to abstain from serotonergic psychedelics during the 15 days before each dosing day and from all psychoactive substances, including alcohol, caffeine and tobacco, during the preceding 24 hours, and to refrain from psychedelic use between sessions.

Following established safety guidelines for human hallucinogen research (Johnson et al., 2008), all candidates underwent a psychiatric interview. Individuals meeting DSM-5 criteria for psychotic, bipolar (including first- and second-degree relatives), personality, dissociative, trauma-related, mood, anxiety, obsessive-compulsive, eating or substance use disorders, or with a history of neurological disorders, were excluded, as were pregnant women and individuals taking psychiatric medication. The complete list of criteria is provided in Muller et al., 2025b.

### Experimental Design

The study employed a semi-naturalistic, observational, self-blinded mixed design: the researchers neither provided nor administered the mushrooms. As the within-subject factor, participants underwent two separate dosing conditions (Dose: High vs. Low). The high-dose condition consisted of 3 g of ground and homogenized dried psilocybin mushrooms, while the low-dose condition consisted of 0.5 g of psilocybin mushrooms mixed with edible mushrooms to match the weight of the capsules. Based on typical alkaloid content in *Psilocybe cubensis* (Goff et al., 2024), these doses correspond to approximately 27–39 mg and 4.5–6.5 mg of psilocybin and psilocin (assuming a combined content of 0.9–1.3% of dry weight). The high dose was chosen to elicit moderate to strong psychedelic effects, given the dose-dependent nature of psilocybin’s acute effects (Hasler et al., 2004; Griffiths et al., 2011). The low dose lies at the upper end of the range typically considered a microdose (0.1–0.5 g of dried mushrooms) and has been shown to produce noticeable subjective effects (Cavanna et al., 2022). It was therefore not intended as an inactive control: rather than contrasting an active condition with a null one, the design assessed whether effects on musical production were intensified at the higher dose. To attenuate potential tolerance effects (Passie et al., 2002; Isbell et al., 1961), the two experimental sessions were separated by an interval of approximately one month. A self-blinding procedure (Szigeti et al., 2021) ensured that neither participants nor researchers knew which dose had been administered. Furthermore, to foster a high level of task engagement, minimize stress, and maintain ecological validity, all measurements were conducted in the comfortable setting of a house in the presence of the research team. The musical improvisation task was part of a larger experimental protocol investigating the acute effects of psilocybin on perception, cognition and creative production, which also included resting-state EEG recordings and additional behavioral tasks, all conducted within the same dosing session. Results from two eye-tracking tasks performed during these sessions, involving the free viewing of paintings and of natural scenes, have been reported previously (Muller et al., 2025a, 2025b). In the final sample, participants correctly identified their experimental condition in 38 of 42 sessions (90%; 19 of 21 participants), with the same rate for both dose conditions.

### MIDI data acquisition and preprocessing

The improvisation task was performed approximately 4 h after capsule ingestion. At this time, subjective effects had passed their peak (2–3 h after ingestion) but remained significantly higher in the high-dose than in the low-dose condition (total VAS at 4 h: 14.95 ± 8.00 vs. 7.91 ± 1.35, *p* = 0.001), as indicated by visual analogue scale ratings collected during the same sessions (Muller et al., 2025b). Across the full sample, the high dose also increased scores on all dimensions of the Altered States of Consciousness Rating Scale (5D-ASC) and the Mystical Experience Questionnaire (MEQ30) (Muller et al., 2025b). Participants were instructed to freely improvise on the MIDI keyboard (Arturia KeyLab Essential 49; Arturia, Grenoble, France) using only the keys, without using the pedal or effect switches, and to avoid playing recognizable or previously known melodies. Before each improvisation, participants were informed that they could play for up to 10 minutes. Each improvisation was recorded as an individual MIDI file for each participant and experimental condition using Ableton Live Lite (Ableton AG, Berlin, Germany).

In their raw state, standard MIDI Files consist of a sequential stream of event-based instructions. Specifically, ’Note On’ and ’Note Off’ messages encode the played pitch, the key velocity (the speed with which the key is struck, which determines the loudness of the note), and the relative time elapsed since the previous event. To facilitate computational analysis, each file was read and parsed using the *pretty_midi* library (Raffel & Ellis, 2014). This library converts the raw relative stream into a structured format by pairing corresponding onset and offset messages, representing each note as a discrete object with an absolute start time and end time (in seconds), while retaining its respective pitch and velocity values. To ensure similar length between participants, all recordings were temporally cropped to retain the first 10 minutes of performance, measured from the onset of the first note played.

### Musical feature extraction

All musical features were computed using custom Python scripts built on NumPy and pandas; the pretty_midi library was used only to parse the MIDI files. Although several toolboxes for symbolic music analysis exist, most of their melodic and rhythmic descriptors assume monophonic input, quantized durations, or an underlying metrical and tonal framework. Because the present recordings consisted of free keyboard improvisations with a polyphonic texture and no fixed meter or tempo, we implemented the metrics described below directly from their definitions, computing them on the actual onset and offset times of each note (in seconds) rather than on quantized, score-like durations.

### Note-level features

For each improvisation, descriptive metrics were computed over the full note set: mean and standard deviation of note duration (in seconds, from key press to key release), mean and standard deviation of pitch (MIDI note number), mean and standard deviation of loudness, indexed by MIDI velocity (1–127, reflecting the speed of each keystroke), note density (number of notes divided by the time elapsed between the first onset and the last offset), pitch range (in semitones, between the highest and lowest pitch), median pitch and number of distinct pitches used.

### Melodic-line features

Due to the inherently polyphonic nature of keyboard improvisation, the musical texture often comprises multiple simultaneous notes and overlapping voices, rather than a purely sequential stream of individually attacked events. Measures of sequential organization, which describe how successive events relate to one another over time, are only meaningful when computed over an ordered, strictly monophonic stream. Applying them directly to the raw, polyphonic note list would conflate harmonic simultaneities with melodic succession and distort these metrics. To address this, a single monophonic line representing the primary melodic voice was first extracted from the polyphonic texture.

#### Melodic line extraction

We developed a custom voice-selection algorithm to reconstruct a monophonic melodic line from the polyphonic texture of each improvisation. The algorithm extends the skyline approach to melody extraction (Uitdenbogerd & Zobel, 1998), which retains the highest-pitched note among simultaneous events. A known limitation of this approach is the selection of accompaniment notes sounding above the melody (Jiang & Dannenberg, 2019). To reduce this problem, our algorithm incorporates additional criteria for melodic continuity and note duration. First, notes were grouped into simultaneous events when consecutive onsets were separated by ≤40 ms, the approximate threshold below which successive onsets are perceived as simultaneous, as previously adopted in voice-separation work (Kilian & Hoos, 2002). Because the 40 ms criterion is applied between consecutive onsets, a fast arpeggio could otherwise be chained into a single group; the total span of any group was therefore limited to 60 ms from its first note, a heuristic value chosen to tolerate slight onset spread within chords while excluding arpeggiated sequences.

Within each group, candidates were restricted to the two highest-pitched notes, which preserves the bias toward the upper voice while allowing the algorithm to skip a single accompaniment note sounding above the melody. For the first event of each improvisation, the highest note was selected; for every subsequent event, the candidate with the lowest value of a weighted cost function was selected. The cost combined three terms, each scaled to the 0-1 range. The first term favored melodic continuity, reflecting the role of pitch proximity in the perceptual grouping of successive notes into a single voice (Cambouropoulos, 2008; Huron, 2001). It was computed as the absolute distance in semitones from the previously selected pitch, divided by 12 and capped at 1, so that leaps of an octave or more received the maximum cost. The second term favored the upper voice, consistent with the perceptual salience of the highest voice in polyphonic music (Trainor et al., 2014), and was computed as the distance from the highest pitch in the group divided by the pitch range of the group. The third term penalized short notes to avoid selecting ornamental events; it was computed as 80 ms divided by the note’s duration and capped at 1, so that notes of 80 ms or shorter received the maximum penalty. These terms were weighted 1.0, 0.5 and 0.3, respectively. The weights were set heuristically to reflect the relative importance of each criterion: pitch proximity, the primary cue for grouping successive notes into a single voice, received the largest weight; the preference for the upper voice received an intermediate weight, since candidates were already restricted to the two highest notes of each group; and the duration penalty received the smallest weight, so that it would mainly influence the selection when the other two criteria did not clearly favor one candidate.

Finally, a monophony control step trimmed residual temporal overlaps between consecutive notes and discarded events with a final duration below 30 ms, a heuristic threshold intended to remove spurious MIDI events and accidental key touches (“ghost notes”). The extracted melodic lines were verified by listening to a subset of the exported melodies.

From the extracted melodic line, we derived a set of metrics capturing its temporal and structural organization: melodic note density (number of melodic-line notes per second), the entropy of the pitch, interval and interval-class distributions, local rhythmic variability, articulation, melodic contour, motif rate, and harmonization rate. Except for note density, each of these metrics is defined in the paragraphs that follow. Articulation was computed following Mesz et al. (2011); the remaining metrics were defined for the present study, building on standard measures where indicated.

#### Entropy

To quantify the diversity and unpredictability of pitch, interval, and interval-class content, normalized Shannon entropy (Shannon, 1948) was computed for each of these three distributions. For a given categorical variable with *k* observed categories and relative frequencies *p*_1_, …, *p_k_*, normalized entropy was calculated as

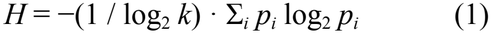

where dividing by log_2_ *k*, the maximum possible entropy for *k* categories, ensures that values range from 0 (a single value used exclusively) to 1 (all observed values used with equal frequency), independent of the number of distinct categories actually present in a given improvisation. For interval entropy, *k* corresponds to the number of distinct signed intervals observed (interval alphabet size), which was also retained as a feature.

#### Local rhythmic variability

In a musical improvisation there is no fixed, pre-established tempo against which timing regularity can be evaluated: unlike performances of a notated score, the performer is free to accelerate, decelerate, or shift pulse continuously over the course of the piece, and the intended tempo at any given moment is not known in advance and may itself drift gradually across the 10 minutes of recording. Standard measures of timing variability that assume a single, stable tempo for the whole excerpt (e.g., the overall coefficient of variation of note-to-note timing) would therefore conflate two different phenomena: genuine local unevenness in timing, and slow, intentional changes in overall tempo across the improvisation. To isolate local unevenness, we measured the timing of each note relative to a tempo estimated from the immediately preceding notes and continuously updated throughout the improvisation, so that gradual tempo changes are not counted as timing irregularity. This measure was built on the inter-onset interval (IOI), defined as the time elapsed between the onset of one note in the melodic line and the onset of the immediately following note. Unlike note duration, the IOI reflects the pacing of successive attacks regardless of how long each note is held or whether notes overlap, and is therefore well suited to characterize rhythmic timing in a performed sequence.

Specifically, for each inter-onset interval IOI*_t_*, a local pulse was defined as the median of the *w* = 11 immediately preceding IOIs:

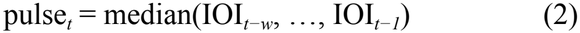

Each IOI was then expressed as a ratio to this local pulse, *r_t_* = IOI*_t_* / pulse, and log-transformed (natural logarithm), so that equal proportional speeding-up and slowing-down are symmetric around zero. Local rhythmic variability was defined as the median absolute deviation of this log-ratio:

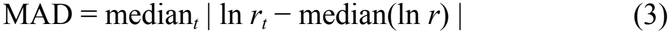

Higher values indicate that individual IOIs depart more strongly, in either direction, from the tempo established by the immediately preceding events. The first *w* IOIs of each improvisation were used only to initialize the local pulse and were not themselves included in the computation; non-positive IOIs were discarded beforehand. The window length of *w* = 11 IOIs was chosen as a compromise between two competing requirements: shorter windows follow tempo changes more closely but yield a noisier estimate of the local pulse, whereas longer windows provide a more stable reference but adapt more slowly to genuine tempo changes, which would then be counted as timing irregularity. An odd window length was used so that the local pulse always corresponds to an observed IOI.

#### Articulation

Articulation was estimated by comparing each note’s sounding duration to the time available until the onset of the following note (Mesz et al., 2011). For note *i*, with duration *d_i_* and inter-onset interval to the next note IOI*_i_*, articulation was defined as

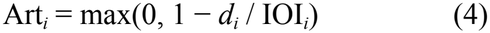

Values close to 0 indicate that a note is held for nearly the entire interval before the next onset (legato-like playing), whereas values approaching 1 indicate that the note is released well before the next onset, leaving a temporal gap (staccato-like playing). The mean and standard deviation of Art*_i_* across consecutive notes in the melodic line were computed for each improvisation, characterizing, respectively, the overall articulation style and its consistency.

#### Melodic contour

Each melodic interval was reduced to its directional sign,

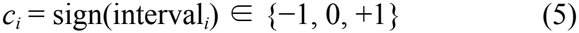

corresponding to descending, repeated, and ascending motion, respectively. The relative frequency of each contour category (*p*_−1_, *p*_0_, *p*_+1_) was computed to describe the overall directional tendency of the melodic line, and the normalized Shannon entropy of this three-category distribution (as defined above (1), with *k* = 3) was used to quantify how evenly the improvisation alternated between ascending, descending, and repeated motion versus favoring a single direction.

#### Melodic motifs

To capture the use of recurring structural patterns, we searched for repeated subsequences (n-grams of lengths 3 to 7) within the sequence of signed melodic intervals. The lower bound excluded very short patterns, which are likely to recur by chance. The upper bound restricted the search to brief patterns, in line with the characterization of musical motifs as short, recurring structural units (Cambouropoulos, 2006; Wang et al., 2025), so that the measure reflects motif-level repetition rather than the recurrence of longer passages. Motifs were considered valid only if they occurred at least twice (*f* ≥ 2). Occurrences were counted with a sliding window advancing one interval at a time, so overlapping occurrences were included; each n-gram length was counted independently, so the sub-patterns of a repeated longer motif also contributed to the counts of shorter lengths. To establish a standardized measure of melodic repetitiveness, the frequencies of all valid motifs were normalized by the total duration of the improvisation in minutes. These values were then summed to extract a single global metric (*motif rate*), representing the total rate of recurring interval motifs per minute.

#### Harmonization rate

Proportion of melodic notes accompanied by a chord, defined as three or more notes in the full texture struck within 80 ms of each other. This window accommodates the onset asynchronies typical of nominally simultaneous notes in piano performance (20–50 ms in skilled pianists; Palmer, 1996), while allowing for the larger asynchronies expected in participants without musical training.

Table 1 summarizes the complete set of 24 features extracted for each improvisation along with their description.

**Table 1.** Note-level and melodic-line features extracted from each MIDI improvisation. *Note-level features are computed over the complete, unfiltered note set; melodic-line features are computed over the monophonic melodic line extracted from the polyphonic texture. SD = standard deviation; MAD = median absolute deviation; IOI = inter-onset interval*.

| **Metric** | **Description** |
|---|---|
| ***Note-level features*** (computed over all notes) |  |
| Duration (mean, SD) | Mean and standard deviation of note duration |
| Pitch (mean, SD) | Mean and standard deviation of note pitch (MIDI number) |
| Loudness (mean, SD) | Mean and standard deviation of note velocity |
| Note density | Number of notes per second |
| Pitch range | Difference between highest and lowest pitch used |
| Median pitch | Median pitch across all notes |
| Number of distinct pitches | Count of unique pitch values used |
| ***Melodic-line features*** (computed over the extracted melodic line) |  |
| Melodic note density | Number of melodic-line notes per second |
| Pitch entropy | Normalized Shannon entropy of the pitch distribution |
| Interval entropy | Normalized Shannon entropy of the signed-interval distribution |
| Interval alphabet size | Number of distinct interval values observed (used to normalize interval entropy) |
| Interval-class entropy | Normalized Shannon entropy of the interval-class (mod 12) distribution |
| Local rhythmic variability | MAD of the log-ratio between each IOI and the local (11-IOI) pulse |
| Articulation (mean, SD) | Mean and SD of 1 − duration/IOI, clipped at 0 (legato–staccato balance) |
| Contour proportion (descending, repeated, ascending) | Relative frequency of each interval-sign category |
| Contour entropy | Normalized Shannon entropy of the 3-category contour distribution |
| Motif rate | Frequency of recurring interval n-grams (length 3–7), per minute |
| Harmonization rate | Proportion of melodic notes temporally coinciding with a detected chord |

### Statistical analysis of musical features

Numerical variables derived from the previous steps (note-level and melodic-line features) were integrated into a single dataset per subject and condition. To evaluate the effects of dose (within-subject factor), musical training (between-subject factor), and their interaction on each variable, a mixed-design ANOVA was fitted per variable, with subject as the repeated-measures unit. Resulting *p*-values were corrected for multiple comparisons using the Benjamini-Hochberg (FDR) procedure (Benjamini & Hochberg, 1995), applied separately within each source of variation (dose, musical training, interaction). All analyses were performed in Python using the pingouin package (v0.7.0) (Vallat, 2018). FDR-corrected *p*-values are reported alongside uncorrected values, and only effects surviving FDR correction within their respective source were interpreted as robust findings; effects significant only at the uncorrected level are reported as exploratory findings. For interactions significant at the uncorrected level, exploratory post-hoc comparisons between dose conditions were performed within each group using Wilcoxon signed-rank tests, Bonferroni-corrected for the two groups, with paired t-tests as a sensitivity analysis. Confidence intervals shown in the figures are 95% bootstrap intervals (1,000 resamples).

### Principal component analysis

To reduce the dimensionality of the combined set of note-level and melodic-line features and explore joint patterns of variation, principal component analysis (PCA) was performed. Numerical variables were standardized (zero mean, unit variance) prior to model fitting, and PCA was performed with scikit-learn (Pedregosa et al., 2011). PCA was fitted on all performances pooled across participants and dose conditions, using all 24 features in Table 1, and the first two principal components were retained for subsequent analyses. Because the three contour proportions (descending, repeated and ascending) sum to one, they are linearly dependent; this produces one component with zero variance but does not affect the leading components. The same mixed-design ANOVA procedure described above, including FDR correction, was applied to the scores of each retained component to evaluate the effects of dose, musical training, and their interaction.

### Computational modeling of melodic and temporal predictability

To complement the descriptive and structural features described above, sequential melodic and temporal predictability was estimated using IDyOMpy (Marion et al., 2025), a Python implementation of the Information Dynamics of Music (IDyOM) framework (Pearce, 2015). IDyOM is a variable-order Markov model that, at each event in a sequence, estimates a probability distribution over possible continuations based on patterns previously observed within the sequence, and quantifies, for each event, its information content (IC), defined as IC = −log2 p(event | context), and the entropy of the model’s predictive distribution at that point. Higher IC values indicate events that were less expected given the preceding context, whereas entropy reflects the overall uncertainty of the prediction, independent of the outcome that actually occurred.

Models were fitted separately for two viewpoints derived from the monophonic line extracted as described above (see *Melodic line extraction*): *interval* (the signed pitch distance, in semitones, between consecutive notes) and *length* (the quantized duration of each note). For each viewpoint, only the short-term component of the model was used, i.e., each model was trained exclusively on the participant’s own improvisation, without a long-term component derived from an external corpus. The decision to exclude a long-term model trained on an external corpus was driven by the specific characteristics of both the task and the participants. First, the generated improvisations were entirely free-form and often highly unstructured, lacking the strict metric and tonal frameworks typically found in standard musical corpora. Second, our sample included non-musicians, whose generative output is less constrained by formal internalized stylistic rules. Applying a conventional long-term model to these performances would have primarily measured the extent to which an improvisation deviated from normative musical conventions, rather than evaluating its intrinsic structure. Restricting the models to the short-term component therefore isolates the internal consistency and local predictability of each improvisation as it unfolds in real time, independently of its adherence to external stylistic norms.

Predictions from the different context lengths were combined using IDyOMpy’s order-merging strategy, which computes an arithmetic mean of the predictive distributions weighted by the inverse of their normalized entropies, so that predictions from more informative and certain contexts are prioritized. This setting was kept fixed across all analyses.

For a subset of events (hereafter, saturated events), the model assigns a near-zero probability to the observed continuation (i.e., a pitch interval or duration value/context that had not occurred anywhere earlier in that improvisation), yielding the maximum information content allowed by IDyOMpy (52 bits, corresponding to the minimum probability that it assigns to unseen events, set to the machine epsilon of 2⁻⁵²). Saturated events were not removed from the analyses: because IC was summarized per improvisation with the median (see *Statistical analysis of IDyOM measures*), these values have little influence on the outcome measures. The proportion of saturated events was used only as an indicator of model stability when selecting the quantization parameter (see *Parameter selection* and Supplementary Figure S2a).

### Parameter selection

To process the MIDI files, IDyOMpy requires the specification of two core parameters that directly affect how the Markov chains are built and evaluated: the maximum Markov order and the temporal quantization. Rather than being fixed a priori, both were selected through a systematic sensitivity analysis:

#### Maximum Markov order (max. order)

This parameter sets the upper bound for the length of the n-grams used as context. We explored maximum orders of 1, 3, 5, 8, 10, 15 and 20, first for the interval viewpoint (Supplementary Figure S1) and then for the length viewpoint, once the quantization level had been selected (Supplementary Figure S2b, c).

#### Temporal quantization (q)

Since IDyOMpy requires discrete events to build Markov chains, the continuous MIDI timeline must be discretized. This parameter defines the temporal resolution of the grid (subdivisions per beat), with the beat defined by the default MIDI tempo of 120 bpm (1 beat = 500 ms; e.g., *q* = 6 corresponds to a grid resolution of ≈83 ms). We explored different quantization levels (*q* = 3, 6, 12, 24 and 48; Supplementary Figure S2a) to identify a resolution that preserved distinct rhythmic values while remaining robust to small timing fluctuations.

Unlike metronomic performances, free musical improvisation exhibits high timing variability. Consequently, selecting an appropriate temporal quantization resolution requires a careful balance. If the quantization is excessively fine, the model treats natural motor variance and expressive micro-timing as structural signals; this over-partitions the state space and prevents the model from learning reliable recurrent patterns. Conversely, if the quantization is too coarse, distinct rhythmic categories are merged, leading to a loss of structural detail. Therefore, the quantization parameter must be optimized to capture meaningful rhythmic events without overfitting to small timing fluctuations.

#### Statistical analysis of IDyOM measures

To evaluate the impact of pharmacological intervention and musical training on improvisational predictability, a 2 × 2 mixed-design analysis of variance (ANOVA) was conducted with Dose (Low, High; within-subject) and Musical training (Musicians, Non-musicians; between-subject) as factors. For this analysis, the median was selected over the mean to aggregate the event-level metrics (Information Content and Entropy) for each performance. Information Content distributions in free improvisation exhibit extreme right-skewness and high variance due to the intermittent occurrence of highly unpredictable events, such as structural breaks or micro-timing deviations. Because these extreme values represent genuine stylistic phenomena and motor variance rather than measurement errors, these values, including saturated events at the numerical ceiling, were retained. Utilizing the median provides a robust measure of the model’s typical predictive state, effectively mitigating the disproportionate influence of outlier events without discarding valid musical data. As in the analysis of musical features, *p*-values were corrected for multiple comparisons using the Benjamini-Hochberg (FDR) procedure, applied separately within each combination of viewpoint (interval, length) and source of variation.

## Results

### Musical features

Results of the mixed-design ANOVAs are summarized in Table 2.

**Table 2.** Mixed-design ANOVA results for musical features. The table shows only the descriptors with a significant uncorrected effect (*p* < 0.05) of Dose, Musical training, or their Interaction. *F* represents the *F*-statistic, *p* denotes the uncorrected *p*-value, η²p indicates partial eta-squared for effect size, and *p*-FDR represents the *p*-value after False Discovery Rate correction, applied separately within each source of variation across the 24 descriptors. Effects that remained significant after FDR correction are shown in bold. Significant values are denoted by asterisks (* *p* < 0.05, ** *p* < 0.01, *** *p* < 0.001).

| **Musical feature** | **Source** | ***F*** | ***p*** | **η<sup>2</sup>p** | ***p*-FDR** |
|---|---|---|---|---|---|
| Mean duration | Interaction | 11.251 | **0.003 | 0.372 | 0.080 |
| **Mean duration** | **Dose** | **14.143** | **\*\*0.001** | **0.427** | **\*0.032** |
| Std. duration | Dose | 8.449 | **0.009 | 0.308 | 0.094 |
| Melodic note density | Dose | 7.781 | *0.012 | 0.291 | 0.094 |
| Note density | Dose | 4.754 | *0.042 | 0.200 | 0.252 |
| **Interval entropy** | **Musical training** | **23.284** | **\*\*\* < 0.001** | **0.551** | **\*\*0.002** |
| **Mean articulation** | **Musical training** | **22.825** | **\*\*\* < 0.001** | **0.546** | **\*\*0.002** |
| **Std. pitch** | **Musical training** | **17.122** | **\*\*\* < 0.001** | **0.474** | **\*\*0.004** |
| **Std. articulation** | **Musical training** | **16.058** | **\*\*\* < 0.001** | **0.458** | **\*\*0.005** |
| **Mean duration** | **Musical training** | **14.660** | **\*\*0.001** | **0.436** | **\*\*0.005** |
| **Interval alphabet size** | **Musical training** | **8.819** | **\*\*0.008** | **0.317** | **\*0.031** |
| **Repeated contour proportion** | **Musical training** | **7.910** | **\*0.011** | **0.294** | **\*0.036** |
| **Interval-class entropy** | **Musical training** | **7.711** | **\*0.012** | **0.289** | **\*0.036** |
| **Motif rate** | **Musical training** | **7.041** | **\*0.016** | **0.270** | **\*0.042** |
| **Ascending contour proportion** | **Musical training** | **6.525** | **\*0.019** | **0.256** | **\*0.047** |
| Pitch range | Musical training | 4.512 | *0.047 | 0.192 | 0.103 |

An uncorrected Dose × Musical training interaction was observed for mean duration (*p* = 0.003), although it did not survive the FDR adjustment (*p*-FDR = 0.080), a conservative correction due to the simultaneous testing of 24 descriptors. Exploratory post-hoc tests (Wilcoxon signed-rank) showed longer note durations under the high-dose condition solely for musicians, with no differences observed in non-musicians (Figure 1). This pattern suggests a potential selective effect of the drug on note duration dependent on musical expertise.

**Figure 1.**
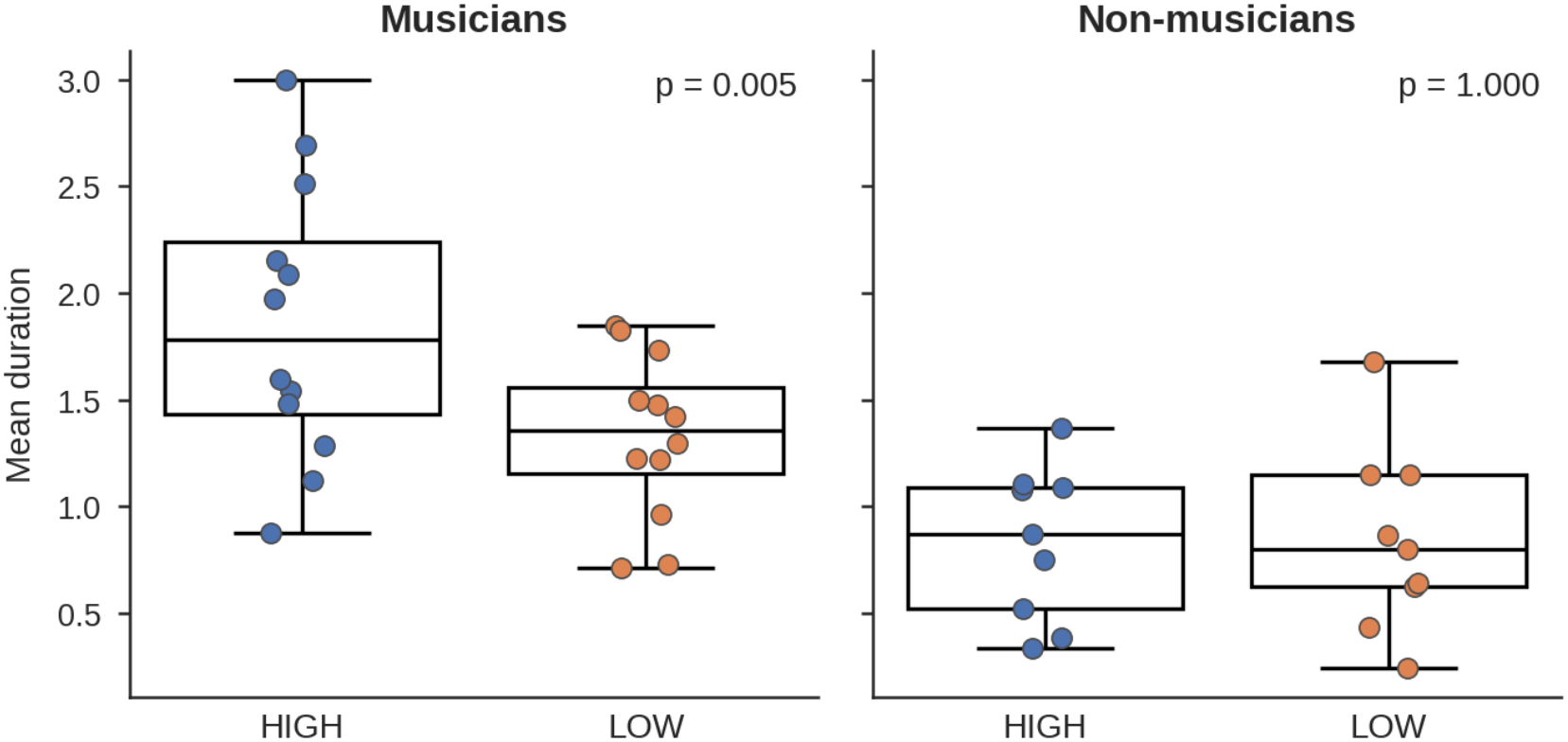
Dose × Musical training interaction on mean note duration. Mean duration under the HIGH (blue) and LOW (orange) dose conditions in musicians (left, *n* = 12) and non-musicians (right, *n* = 9). Each point represents one participant; boxes show the median and interquartile range, and whiskers extend to the most extreme values within 1.5 × the interquartile range. Exploratory post-hoc Wilcoxon signed-rank tests (Bonferroni-corrected) indicated longer note durations under the high dose in musicians but not in non-musicians. The interaction did not survive FDR correction and should be considered exploratory (Table 2).

Regarding the main effect of dose, the analysis revealed a significant impact on mean duration that survived FDR correction. Additionally, uncorrected main effects were observed for the standard deviation of duration, melodic note density, and overall note density (see Table 2). Although these latter temporal and density features did not survive the FDR adjustment, the combined pattern suggests that the high-dose condition primarily influenced the pacing and rhythmic density of the participants’ musical output.

Musical training showed the largest number of effects: after FDR correction, ten features showed a significant main effect of musical training (Table 2; Figure 2). Musicians played longer notes with a more legato and consistent articulation, and their melodic lines showed higher interval and interval-class entropy and a larger proportion of ascending motion. Non-musicians, in contrast, showed greater pitch variability, used a larger number of distinct intervals, and produced more repeated notes and recurring interval motifs (Figure 2). Overall, these results indicate that musical training was associated with differences in the structural, rhythmic, and melodic organization of the participants’ output.

**Figure 2.**
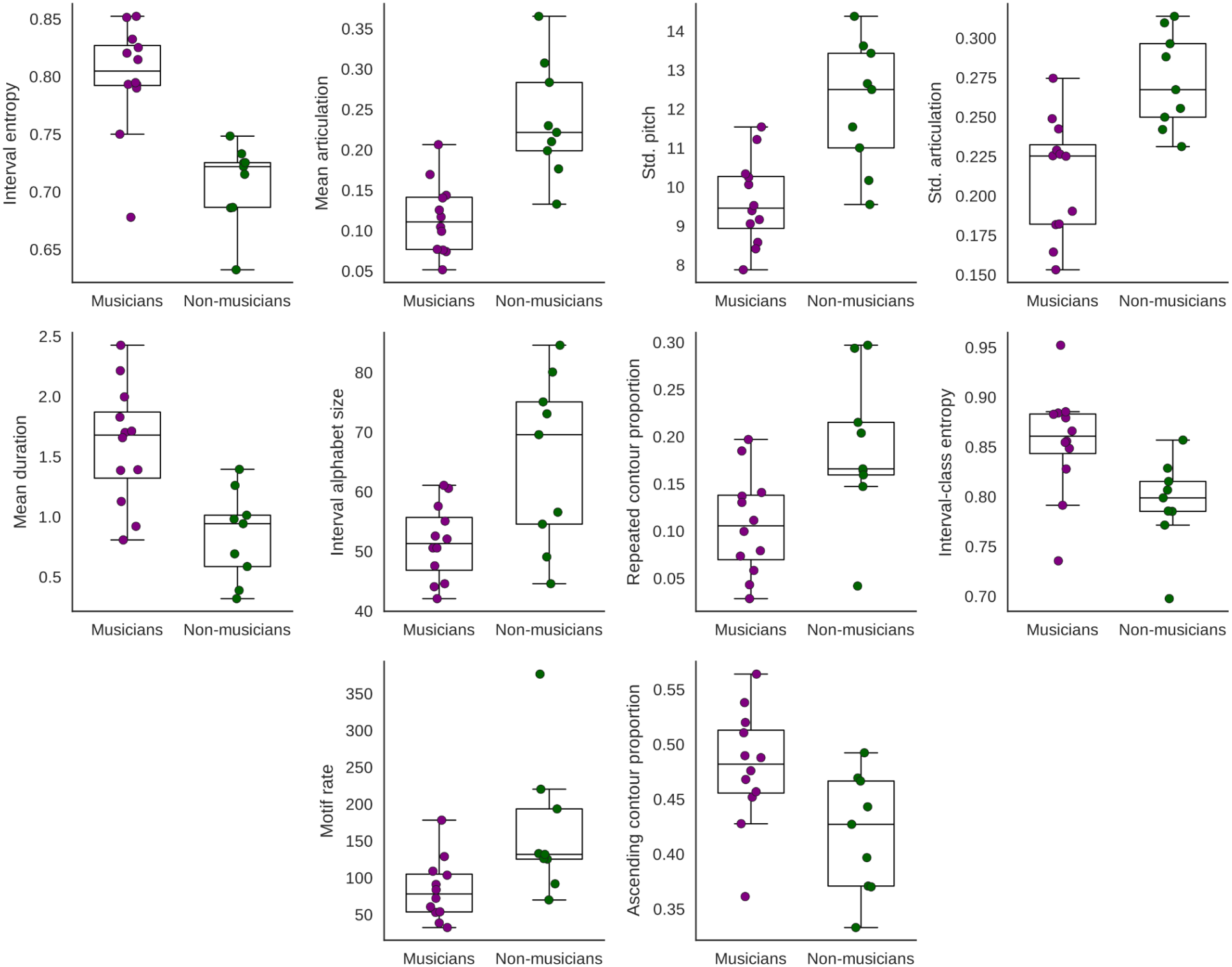
Musical features differing between musicians and non-musicians. Values of the ten features showing a significant main effect of musical training after FDR correction (Table 2), averaged across dose conditions for each participant. Each point represents one participant (purple, musicians, *n* = 12; green, non-musicians, *n* = 9). Boxes show the median and interquartile range, and whiskers extend to the most extreme values within 1.5 × the interquartile range.

### Principal component analysis

Given the multiple individual effects observed in the mixed-design ANOVAs across the 24 performance descriptors, a Principal Component Analysis (PCA) was conducted. The aim of this approach was to explore the underlying structure of the data and determine whether these individual features co-vary to form broader dimensions of musical performance related to dose and musical training.

The first two principal components, which together accounted for 42.7% of the total variance (PC1: 27.5%; PC2: 15.2%; Figure 3a), were retained for further analysis, providing a reduced two-dimensional space to examine the global effects of the experimental variables without the constraints of multiple isolated comparisons (Figure 3b).

**Figure 3.**
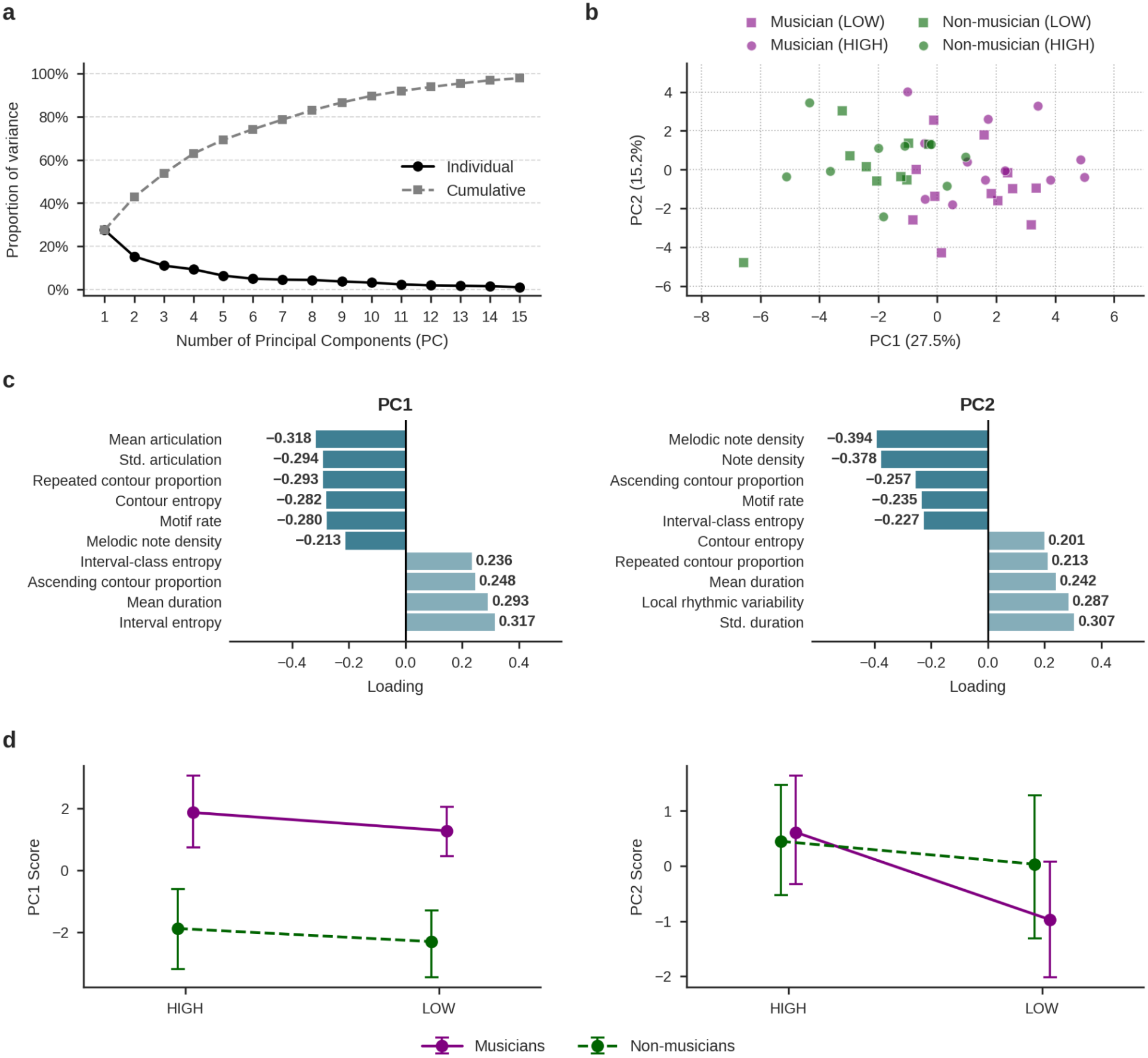
Principal component analysis (PCA) of the 24 performance descriptors. **(a)** Scree plot showing the proportion of variance explained by each of the first 15 principal components (solid black line with circles) and the cumulative explained variance (dashed gray line with squares). **(b)** Individual performances projected onto the PC1–PC2 space. Color indicates musical training (purple, musicians; green, non-musicians) and marker shape indicates dose (squares, LOW; circles, HIGH). **(c)** Loadings of the 10 features with the highest absolute weights for PC1 (left) and PC2 (right); dark bars indicate negative and light bars positive loadings. **(d)** PC1 and PC2 scores as a function of dose (HIGH, LOW) for musicians (purple) and non-musicians (green). Points show group means and error bars show 95% bootstrap confidence intervals. PC1 scores differed between groups (main effect of Musical training), and PC2 scores differed by dose (main effect of Dose).

As shown in Figure 3c, PC1 represented a dimension of melodic structure and execution technique. The positive pole was driven by intervallic exploration (*Interval entropy*, *Interval-class entropy*), upward melodic movement (*Ascending contour proportion*), and longer notes (*Mean duration*). Conversely, the negative pole was heavily defined by execution mechanics, with a more detached and less consistent articulation (*Mean articulation*, *Std. articulation*), structural repetition (*Repeated contour proportion*, *Motif rate*), a more balanced use of melodic directions (*Contour entropy*), and higher *Melodic note density* (Figure 3c, left).

In turn, PC2 represented a dimension of rhythmic flexibility. The positive pole was defined by temporal variability (*Std. duration*, *Local rhythmic variability*) and longer note values (*Mean duration*), alongside a more balanced use of melodic directions, including more repeated notes (*Repeated contour proportion*, *Contour entropy*). This contrasted sharply with the negative pole, which was dominated by rapid execution and density (*Note density*, *Melodic note density*), as well as upward melodic movement (*Ascending contour proportion*), a higher *Motif rate* and *Interval-class entropy* (Figure 3c, right).

#### Effect of Musical training on PC1

PC1 showed a significant main effect of musical training that survived FDR correction (Table 3): musicians predominantly occupied the positive pole of PC1 (intervallic exploration, longer notes), whereas non-musicians clustered towards the negative pole (higher note density and structural repetition) (Figure 3b, d). Neither Dose nor the interaction had a significant effect on PC1.

**Table 3.** Mixed-design ANOVA results for principal component scores. The table presents the statistical results for the main effects of Dose, Musical training, and their Interaction on the extracted scores for PC1 (melodic structure) and PC2 (rhythmic flexibility). *F* represents the *F*-statistic, *p* denotes the uncorrected *p*-value, η²p indicates partial eta-squared for effect size, and *p*-FDR represents the *p*-value after False Discovery Rate correction. Significant values are denoted by asterisks (* *p* < 0.05, *** *p* < 0.001). Effects that remained significant after FDR correction are shown in bold.

| **PC** | **Source** | ***F*** | ***p*** | **η<sup>2</sup>p** | ***p*-FDR** |
|---|---|---|---|---|---|
| PC1 | Interaction | 0.035 | 0.854 | 0.002 | 0.854 |
| PC1 | Dose | 1.329 | 0.263 | 0.065 | 0.263 |
| **PC1** | **Musical training** | **27.450** | **\*\*\* < 0.001** | **0.591** | **\*\*\* < 0.001** |
| PC2 | Interaction | 5.309 | *0.033 | 0.218 | 0.065 |
| **PC2** | **Dose** | **18.634** | **\*\*\* < 0.001** | **0.495** | **\*\*\* < 0.001** |
| PC2 | Musical training | 0.281 | 0.602 | 0.015 | 0.602 |

#### Effect of Dose on PC2

PC2 showed a significant main effect of Dose that survived FDR correction, with higher PC2 scores under the high dose (Figure 3d), indicating longer and more variable note durations and lower note density. Musical training had no significant effect on PC2.

A nominally significant Dose × Musical training interaction was also observed for PC2 (uncorrected *p* = 0.033), but it did not survive FDR correction (*p*-FDR = 0.065) and should therefore be considered an exploratory finding. As illustrated in Figure 3d, PC2 scores of non-musicians remained relatively stable across dose conditions, whereas musicians showed lower PC2 scores under the low dose than under the high dose, a pattern consistent with the Dose × Musical training interaction observed for mean note duration (Figure 1).

### Computational modeling of melodic and temporal predictability (IDyOM)

Model parameters were selected from the learning curves and an analysis of the balance between model complexity and quality (Supplementary Figures S1 and S2; details in the Supplementary Material). For both viewpoints, the learning curves reached a plateau at a maximum order of 8, which was therefore used in all models; predictive outcomes for the interval viewpoint were invariant across quantization levels. For the length viewpoint, *q* = 6 offered the best compromise between alphabet size (the number of distinct duration values after quantization) and the proportion of saturated events.

Using the optimal parameters established above (max. order = 8; *q* = 6 for length), we ran the IDyOM models separately on each of the 42 improvisations (one per participant and dose condition) to estimate Information Content (IC) and Model Entropy at the event level for both the interval and length viewpoints. All statistical results, including main effects, interactions, and effect sizes for both viewpoints, are summarized in Table 4.

**Table 4.**
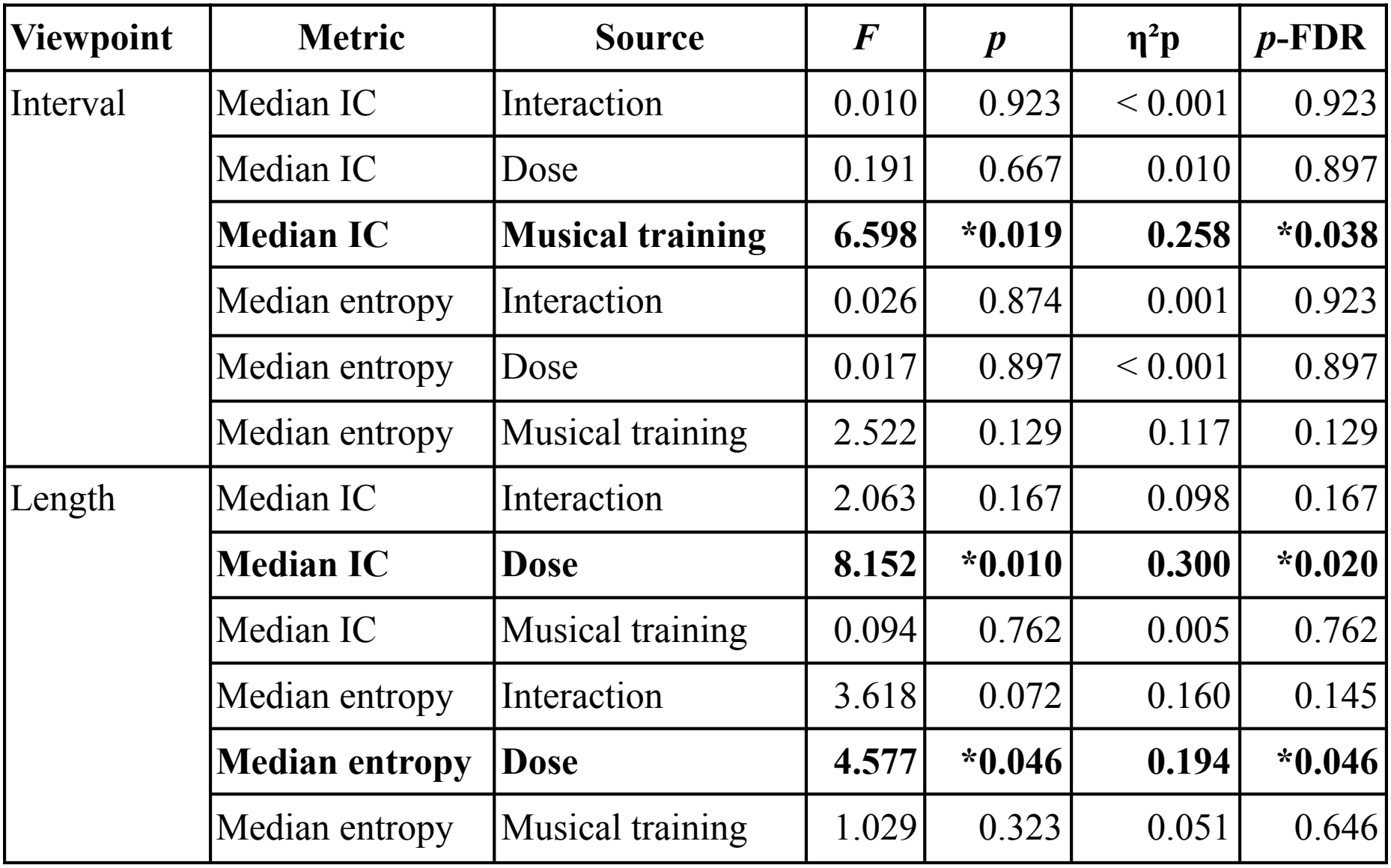
Mixed-design ANOVA results for IDyOM measures. The table presents the results for the main effects of Dose, Musical training, and their Interaction on the median information content (IC) and median model entropy for the interval and length viewpoints. *F* represents the *F*-statistic, *p* denotes the uncorrected *p*-value, η²p indicates partial eta-squared for effect size, and *p*-FDR represents the *p*-value after False Discovery Rate correction, applied separately within each combination of viewpoint and source of variation. Significant values are denoted by an asterisk (* *p* < 0.05). Effects that remained significant after FDR correction are shown in bold.

Overall, the results revealed domain-specific effects: musical training modulated the melodic dimension of the improvisations, whereas pharmacological intervention modulated the temporal dimension (Table 4). Figure 4 displays the three measures that showed significant effects after FDR correction: median IC for the interval viewpoint, and median IC and median entropy for the length viewpoint.

**Figure 4.**
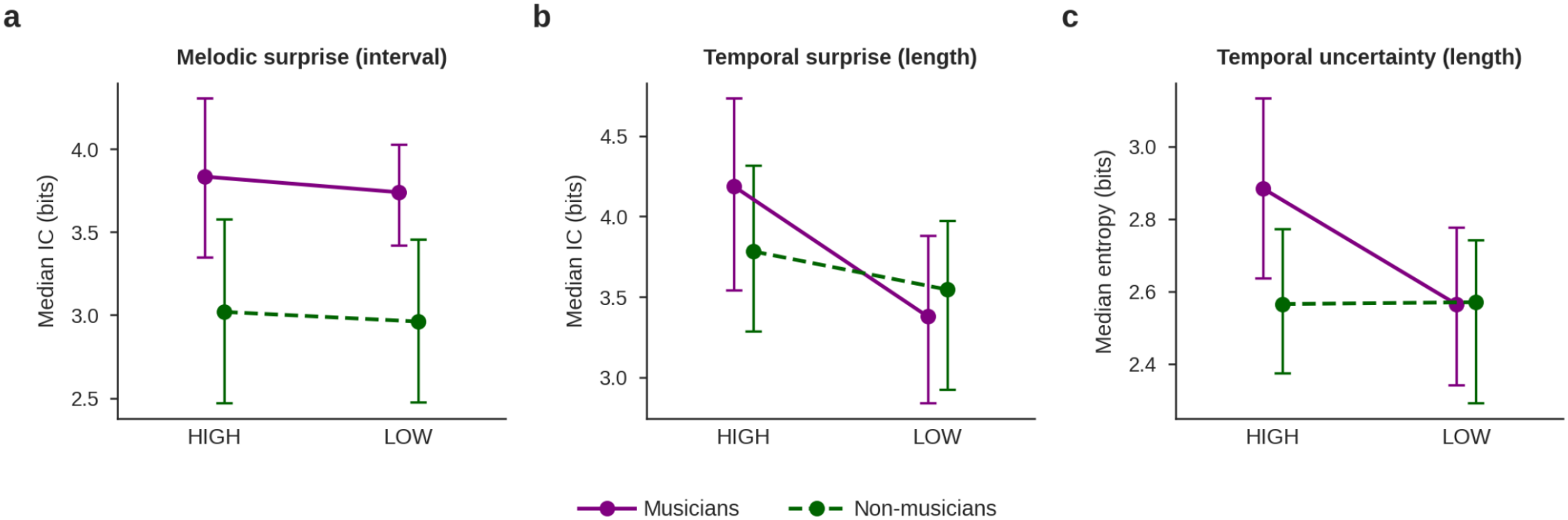
IDyOM information content and entropy as a function of dose and musical training. Group means (points) and 95% bootstrap confidence intervals (error bars) of the median information content (IC; higher values indicate less predictable events) and the median model entropy for musicians (solid purple) and non-musicians (dashed green) under the HIGH and LOW dose conditions. Only descriptors with a significant effect after FDR correction are shown. **(a)** Interval viewpoint, median IC: musicians produced less predictable pitch sequences than non-musicians (main effect of Musical training). **(b)** Length viewpoint, median IC: IC was higher under the high dose (main effect of Dose). **(c)** Length viewpoint, median entropy: entropy was higher under the high dose (main effect of Dose). No other main effect or interaction was significant (Table 4).

Regarding the melodic dimension (*interval* viewpoint), the ANOVA indicated a significant main effect of Musical training on the median Information Content. As depicted in Figure 4a, musicians produced less predictable pitch sequences than non-musicians. Notably, there was no significant main effect of Dose and no significant interaction, suggesting that melodic predictability is more closely associated with musical expertise than with pharmacological manipulation.

In contrast, the temporal dimension (*length* viewpoint) was selectively modulated by pharmacological intervention rather than musical training. The pharmacological intervention affected rhythmic structure, yielding a significant main effect of Dose on both median Information Content and median Model Entropy. As illustrated in Figures 4b and 4c, the high-dose condition significantly increased both the temporal "surprise" of individual events (IC) and the model’s overall uncertainty regarding future rhythmic continuations (Entropy). For this temporal domain, neither Musical training nor the interaction term yielded significant effects across any metric.

## Discussion

We investigated the effects of two doses of psilocybin-containing mushrooms on spontaneous musical improvisation, using quantitative descriptors of musical performance and computational measures of sequential predictability. Our findings revealed distinct contributions of psychedelic dose and musical expertise to different dimensions of musical production. The higher dose increased mean note duration, consistent with a slowing of musical output, with an exploratory interaction suggesting that this effect was more pronounced among participants with prior musical training. Musical expertise, in turn, was associated with differences across several descriptors of melodic organization and performance technique, consistent with a broader musical repertoire and more differentiated execution. Principal component analysis further revealed two dimensions that were differentially sensitive to musical expertise and dose, broadly reflecting melodic structure and execution technique (PC1) and rhythmic flexibility (PC2), respectively. Finally, computational modeling showed that musical expertise was associated with greater melodic information content, whereas the higher dose increased the information content and predictive entropy of note durations. Together, these findings suggest that psychedelic dose and musical expertise modulate partly distinct aspects of musical production, with the effects of psilocybin being particularly apparent in the temporal organization of improvisation.

The effects of psychedelic dose on temporal features are broadly consistent with previous evidence that psychedelics alter temporal perception and the control of temporally structured behavior. Wittmann et al. (2007) found that psilocybin impaired the reproduction of intervals longer than 2.5 seconds and sensorimotor synchronization at intervals exceeding 2 seconds, while also slowing participants’ preferred tapping rate. More recently, Scholle et al. (2026) reported reduced temporal precision and subjective slowing of time under psilocybin, particularly for intervals longer than 2 seconds. Complementary findings by Yanakieva et al. (2019) showed that even low doses of LSD increased the reproduction of suprasecond intervals. Together, these findings suggest that serotonergic psychedelics influence both temporal estimation and the voluntary control of temporally structured behavior. Our observation of longer note durations under the higher dose is compatible with these effects, particularly the slowing of spontaneous tapping reported by Wittmann and colleagues. Nevertheless, note duration during free improvisation reflects not only temporal control but also expressive and compositional decisions. Thus, while our results extend the study of psychedelic-induced temporal alterations to spontaneous musical behavior, they do not establish that changes in interval timing or sensorimotor synchronization directly mediate the observed effects.

An exploratory finding was that the effect of dose on mean note duration appeared to depend on musical expertise. Post-hoc analyses suggested that the increase in note duration under the higher dose was primarily observed among musically trained participants. One possible interpretation is that individuals with musical training rely more extensively on internally maintained temporal representations and sensorimotor coordination when organizing their improvisations, potentially making their performances more sensitive to psychedelic-induced alterations in these processes. Previous research has demonstrated that musical expertise improves temporal control and sensorimotor synchronization, and that skilled performers can generate expressive timing patterns on the basis of internal musical representations (Chen et al., 2008; Repp, 2010, 1999; Drake & Palmer, 2000; Karpati et al., 2016). Alternatively, the greater sensitivity of trained musicians could reflect their ability to intentionally vary note duration and phrasing, rather than a direct consequence of impaired temporal control.

Musical training was also associated with widespread differences in the structural and expressive characteristics of the improvisations. In particular, trained participants differed in measures of interval diversity and entropy, melodic contour, motif recurrence, and pitch variability, suggesting that prior expertise shapes the repertoire of musical elements available during spontaneous composition. Training also influenced articulation measures and note duration, which are sensitive to the temporal coordination and expressive control required for keyboard performance. These observations are broadly consistent with previous research showing that musical expertise involves the acquisition of increasingly sophisticated representations of musical structure, together with improvements in movement planning, timing precision, and motor control (Drake & Palmer, 2000; Goebl & Palmer, 2013). Importantly, greater statistical diversity should not be equated with greater musical quality. Nevertheless, the sensitivity of these descriptors to musical background suggests that quantitative analyses of freely generated musical sequences can capture meaningful differences associated with acquired musical skills.

The distinct contributions of musical expertise and psychedelic dose were further summarized by the principal component analysis. PC1, which was strongly associated with musical training, combined descriptors of melodic diversity and structure with measures of articulation and note density, suggesting a dimension encompassing both the organization of musical material and aspects of performance technique. In contrast, PC2 was primarily sensitive to dose and was characterized by positive contributions from note duration and local rhythmic variability, together with negative contributions from note density. This pattern can be interpreted as a relative *temporal decompression* of musical production under the higher dose, characterized by longer notes, reduced event density, and greater variability in the temporal unfolding of the improvisation. The association between dose and PC2 is consistent with the effects observed for individual temporal descriptors and provides a complementary, multivariate characterization of these changes. An exploratory interaction between dose and musical expertise was also observed for PC2, paralleling the pattern found for mean note duration, although neither interaction survived multiple-comparison correction. These findings suggest that the temporal effects of psilocybin may be particularly apparent in trained musicians, while also illustrating the value of dimensionality reduction for identifying coordinated changes across multiple aspects of musical behavior.

Beyond its effects on temporal performance, an important question is whether psilocybin alters the generative processes underlying musical improvisation. Anecdotal accounts and empirical research have long associated psychedelics with increased originality and creative exploration (Krippner, 1985; Girn et al., 2020; Costa, 2023; Du et al., 2025; Attig & Krippner, 2025), an idea that has received renewed theoretical attention through models proposing that psychedelics increase neural entropy and relax the influence of established cognitive constraints (Carhart-Harris & Friston, 2019). Evaluating creativity directly, however, requires assessing dimensions such as originality, appropriateness, and aesthetic quality, which cannot be inferred from simple statistical properties of musical sequences. We therefore adopted a complementary approach, using a variable-order Markov model to quantify the predictability of melodic intervals and note durations within each improvisation. These analyses revealed that musical expertise was associated with higher information content for melodic intervals, consistent with a greater tendency to produce statistically unexpected melodic continuations. In contrast, psychedelic dose did not significantly affect melodic predictability, but the higher dose increased both information content and predictive entropy for note durations, suggesting less predictable temporal sequences. Thus, rather than producing a generalized increase in the unpredictability of musical output, psilocybin appeared to affect a specific temporal dimension of musical organization. This domain specificity is important when considering theoretical proposals linking psychedelics to increased entropy, as changes in neural dynamics need not translate uniformly into the statistical properties of complex behavior (Carhart-Harris, 2018, 2026; Carhart-Harris et al., 2014; Moses et al., 2026). Moreover, the increased unpredictability of note durations could arise partly from changes in performance timing rather than from altered higher-order compositional processes. Our findings therefore do not establish that psilocybin enhances musical creativity, but they provide a framework for investigating how altered states of consciousness influence the statistical organization of spontaneous artistic production. Future studies could complement such analyses with expert evaluations of musical originality and quality, as well as computational measures of novelty relative to independent musical corpora (Eisenberg & Thompson, 2003; Loui, 2018).

Some limitations should be considered when interpreting these findings. First, although the mushroom material was homogenized to improve dosing consistency, doses were defined by the mass of dried mushrooms rather than by chemically verified alkaloid concentrations, introducing uncertainty regarding the precise amount of psilocybin and related compounds administered. Second, despite the self-blinding procedure, most participants correctly identified their experimental condition, potentially introducing expectancy-related influences on behavior. This is a well-known challenge in psychedelic research rather than a specific shortcoming of our design: the pronounced subjective effects of psychedelics make blinding difficult to maintain even in placebo-controlled trials (Butler et al., 2022; Muthukumaraswamy et al., 2021). Although MIDI-derived measures are less susceptible to some forms of reporting bias than subjective assessments, they cannot be assumed to be fully independent of the participants’ expectations. Furthermore, the comparison involved two active doses rather than a placebo condition, contributing to the blinding but simultaneously limiting conclusions to differences between dose conditions. The relatively small sample, the inclusion of participants with prior psychedelic experience, and the exploratory nature of the analyses also constrain generalizability. Given the absence of closely related previous empirical research, our hypotheses were not preregistered, and multiple statistical comparisons were necessary to characterize the range of musical behaviors under investigation. To reduce the risk of false-positive findings, we applied false discovery rate corrections and distinguished robust main effects from interactions that were significant only before correction. Finally, the interpretation of computational measures of musical predictability depends on modeling choices, including temporal quantization and the use of models trained on individual improvisations. These choices should be considered when relating changes in statistical predictability to higher-order cognitive processes.

Despite these limitations, our study illustrates several advantages of investigating psychedelic effects through complex, spontaneously generated behavior. Conventional experimental approaches typically characterize cognitive function using accuracy, reaction times, or performance relative to externally defined task goals (Ruff & Huettel, 2014). Although such paradigms provide important experimental control and high internal validity, their interpretation can become challenging when psychedelics simultaneously alter perception, attention, motivation, and task engagement (Tagliazucchi, 2022). Moreover, the artificial setting of laboratory experiments may compromise generalizability to natural environments, thus reducing external validity (Carvalho et al., 2025). Musical improvisation offers a complementary approach: it is a complex behavior that combines perceptual, motor, and cognitive processes, yet does not require performance to be evaluated in terms of a single correct response (Beaty, 2015). By combining a semi-naturalistic setting with minimally invasive MIDI recordings, we were able to obtain detailed quantitative measurements while preserving substantial freedom in how participants engaged with the task. Particularly noteworthy is that the observed temporal changes parallel previous findings from controlled tapping and timing experiments (Wittmann et al., 2007), suggesting that some psychedelic effects documented in conventional cognitive paradigms can also be detected during spontaneous, self-generated behavior. More generally, allowing participants to engage in meaningful and relatively unconstrained activities may help preserve the ecological validity of psychedelic research and, when appropriately implemented, may offer a less intrusive and potentially more comfortable alternative to demanding laboratory tasks.

In conclusion, our findings indicate that psilocybin modulates spontaneous musical production, with its most consistent effects involving the temporal organization and predictability of musical behavior. Musical expertise, in contrast, was primarily associated with differences in melodic structure and performance technique, suggesting that acquired skills and psychedelic-induced alterations of consciousness influence partly distinct dimensions of musical improvisation. More broadly, our results illustrate the potential of combining semi-naturalistic experimental designs with quantitative and computational analyses of complex behavior. Similar approaches could be extended to other forms of spontaneous production, including speech, drawing, movement, and collaborative artistic activities. Such studies may help bridge the gap between the effects of psychedelics documented in highly constrained laboratory tasks and their influence on the rich, self-generated behaviors that characterize human experience.

## Data availability

The MIDI recordings analyzed in this study are deposited on Zenodo (https://doi.org/10.5281/zenodo.24564294).

## References

Abdallah, S., & Plumbley, M. (2009). Information dynamics: Patterns of expectation and surprise in the perception of music. Connection Science, 21(2–3), 89–117. 10.1080/09540090902733756

Attig, S., & Krippner, S. (2025). Hypnosis, Psychedelics, and Creativity: An Overview and Analysis. International Journal of Clinical and Experimental Hypnosis, 73(4), 485–508. 10.1080/00207144.2025.2555431

Barrett, F. S., Preller, K. H., & Kaelen, M. (2018). Psychedelics and music: Neuroscience and therapeutic implications. International Review of Psychiatry, 30(4), 350–362. 10.1080/09540261.2018.1484342

Barrett, F. S., Robbins, H., Smooke, D., Brown, J. L., & Griffiths, R. R. (2017). Qualitative and quantitative features of music reported to support peak mystical experiences during psychedelic therapy sessions. Frontiers in Psychology, 8, 1238.

Beaty, R. E. (2015). The neuroscience of musical improvisation. Neuroscience & Biobehavioral Reviews, 51, 108–117.

Benjamini, Y., & Hochberg, Y. (1995). Controlling the False Discovery Rate: A Practical and Powerful Approach to Multiple Testing. Journal of the Royal Statistical Society Series B: Statistical Methodology, 57(1), 289–300. 10.1111/j.2517-6161.1995.tb02031.x

Butler, M., Jelen, L., & Rucker, J. (2022). Expectancy in placebo-controlled trials of psychedelics: If so, so what? Psychopharmacology, 239(10), 3047–3055. 10.1007/s00213-022-06221-6

Cambouropoulos, E. (2006). Musical Parallelism and Melodic Segmentation. Music Perception, 23(3), 249–268. 10.1525/mp.2006.23.3.249

Cambouropoulos, E. (2008). Voice And Stream: Perceptual And Computational Modeling Of Voice Separation. Music Perception, 26(1), 75–94. 10.1525/mp.2008.26.1.75

Carhart-Harris, R. L. (2018). The entropic brain—Revisited. Neuropharmacology, 142, 167–178. 10.1016/j.neuropharm.2018.03.010

Carhart-Harris, R. L. (2026). The entropic brain today. Brain, 149(10), 3362–3378. 10.1093/brain/awag206

Carhart-Harris, R. L., & Friston, K. J. (2019). REBUS and the Anarchic Brain: Toward a Unified Model of the Brain Action of Psychedelics. Pharmacological Reviews, 71(3), 316–344. 10.1124/pr.118.017160

Carhart-Harris, R. L., Leech, R., Hellyer, P. J., Shanahan, M., Feilding, A., Tagliazucchi, E., Chialvo, D. R., & Nutt, D. (2014). The entropic brain: A theory of conscious states informed by neuroimaging research with psychedelic drugs. Frontiers in Human Neuroscience, 8. 10.3389/fnhum.2014.00020

Carhart-Harris, R. L., Roseman, L., Haijen, E., Erritzoe, D., Watts, R., Branchi, I., & Kaelen, M. (2018). Psychedelics and the essential importance of context. Journal of Psychopharmacology, 32(7), 725–731. 10.1177/0269881118754710

Carvalho, L. C., Encantado, J., Kettner, H., Timmermann, C., Veiga, D., & Teixeira, P. J. (2025). A Scoping Review of Research in Naturalistic Studies with Psychedelics. Journal of Psychoactive Drugs, 1–14. 10.1080/02791072.2025.2520221

Cavanna, F., Muller, S., De La Fuente, L. A., Zamberlan, F., Palmucci, M., Janeckova, L., Kuchar, M., Pallavicini, C., & Tagliazucchi, E. (2022). Microdosing with psilocybin mushrooms: A double-blind placebo-controlled study. Translational Psychiatry, 12(1), 307. 10.1038/s41398-022-02039-0

Chen, J. L., Penhune, V. B., & Zatorre, R. J. (2008). Moving on time: Brain network for auditory-motor synchronization is modulated by rhythm complexity and musical training. Journal of Cognitive Neuroscience, 20(2), 226–239.

Cook, L. (2014). Altered states: The American psychedelic aesthetic [PhD Thesis, Northeastern University]. https://search.proquest.com/openview/163e519c8ebcf5342f84e961bed03a80/1?pq-origsite=gscholar&cbl=18750

Costa, M. Â. (2023). A Dose of Creativity: An Integrative Review of the Effects of Serotonergic Psychedelics on Creativity. Journal of Psychoactive Drugs, 55(3), 299–309. 10.1080/02791072.2022.2106805

Drake, C., & Bertrand, D. (2001). The Quest for Universals in Temporal Processing in Music. Annals of the New York Academy of Sciences, 930(1), 17–27. 10.1111/j.1749-6632.2001.tb05722.x

Drake, C., & Palmer, C. (2000). Skill acquisition in music performance: Relations between planning and temporal control. Cognition, 74(1), 1–32.

Du, X., Liu, J., & Wang, X. (2025). The transformational power of psychedelics: Catalysts for creativity, consciousness, and mental health. Molecular Psychiatry, 30(12), 6165–6171. 10.1038/s41380-025-03291-8

Echard, W. (2017). Psychedelic popular music: A history through musical topic theory. Indiana University Press.

Eisenberg, J., & Thompson, W. F. (2003). A Matter of Taste: Evaluating Improvised Music. Creativity Research Journal, 15(2–3), 287–296. 10.1080/10400419.2003.9651421

Girn, M., Mills, C., Roseman, L., Carhart-Harris, R. L., & Christoff, K. (2020). Updating the dynamic framework of thought: Creativity and psychedelics. NeuroImage, 213, 116726. 10.1016/j.neuroimage.2020.116726

Goebl, W., & Palmer, C. (2013). Temporal control and hand movement efficiency in skilled music performance. PloS One, 8(1), e50901.

Goff, R., Smith, M., Islam, S., Sisley, S., Ferguson, J., Kuzdzal, S., Badal, S., Kumar, A. B., Sreenivasan, U., & Schug, K. A. (2024). Determination of psilocybin and psilocin content in multiple *Psilocybe cubensis* mushroom strains using liquid chromatography – tandem mass spectrometry. Analytica Chimica Acta, 1288, 342161. 10.1016/j.aca.2023.342161

Golden, T. L., Magsamen, S., Sandu, C. C., Lin, S., Roebuck, G. M., Shi, K. M., & Barrett, F. S. (2022). Effects of Setting on Psychedelic Experiences, Therapies, and Outcomes: A Rapid Scoping Review of the Literature. In F. S. Barrett & K. H. Preller (Eds.), Disruptive Psychopharmacology (Vol. 56, pp. 35–70). Springer International Publishing. 10.1007/7854_2021_298

Griffiths, R. R., Johnson, M. W., Richards, W. A., Richards, B. D., McCann, U., & Jesse, R. (2011). Psilocybin occasioned mystical-type experiences: Immediate and persisting dose-related effects. Psychopharmacology, 218(4), 649–665. 10.1007/s00213-011-2358-5

Hasler, F., Grimberg, U., Benz, M. A., Huber, T., & Vollenweider, F. X. (2004). Acute psychological and physiological effects of psilocybin in healthy humans: A double-blind, placebo-controlled dose–effect study. Psychopharmacology, 172(2), 145–156. 10.1007/s00213-003-1640-6

Huron, D. (2001). Tone and Voice: A Derivation of the Rules of Voice-Leading from Perceptual Principles. Music Perception, 19(1), 1–64. 10.1525/mp.2001.19.1.1

Isbell, H., Wolbach, A. B., Wikler, A., & Miner, E. J. (1961). Cross tolerance between LSD and psilocybin. Psychopharmacologia, 2(3), 147–159. 10.1007/BF00407974

Iversen, J. R., & Balasubramaniam, R. (2016). Synchronization and temporal processing. Current Opinion in Behavioral Sciences, 8, 175–180.

Janiger, O., & de Rios, M. D. (1989). LSD and creativity. Journal of Psychoactive Drugs, 21(1), 129–134. 10.1080/02791072.1989.10472150

Jerotic, K., Vuust, P., & Kringelbach, M. L. (2024). Psychedelia: The interplay of music and psychedelics. Annals of the New York Academy of Sciences, 1531(1), 12–28. 10.1111/nyas.15082

Jiang, P., Lin, C., & Wang, X. (2025). Psychedelics and time: Exploring altered temporal perception and its implications for consciousness, neuroscience, and therapy. Psychedelics, 1(4), 11–14. 10.61373/pp025p.0041

Jiang, Z., & Dannenberg, R. B. (2019). Melody Identification in Standard MIDI Files.

Johnson, M., Richards, W., & Griffiths, R. (2008). Human hallucinogen research: Guidelines for safety. Journal of Psychopharmacology, 22(6), 603–620. 10.1177/0269881108093587

Kaelen, M., Barrett, F. S., Roseman, L., Lorenz, R., Family, N., Bolstridge, M., Curran, H. V., Feilding, A., Nutt, D. J., & Carhart-Harris, R. L. (2015). LSD enhances the emotional response to music. Psychopharmacology, 232(19), 3607–3614. 10.1007/s00213-015-4014-y

Kaelen, M., Roseman, L., Kahan, J., Santos-Ribeiro, A., Orban, C., Lorenz, R., Barrett, F. S., Bolstridge, M., Williams, T., Williams, L., Wall, M. B., Feilding, A., Muthukumaraswamy, S., Nutt, D. J., & Carhart-Harris, R. (2016). LSD modulates music-induced imagery via changes in parahippocampal connectivity. European Neuropsychopharmacology, 26(7), 1099–1109. 10.1016/j.euroneuro.2016.03.018

Karpati, F. J., Giacosa, C., Foster, N. E. V., Penhune, V. B., & Hyde, K. L. (2016). Sensorimotor integration is enhanced in dancers and musicians. Experimental Brain Research, 234(3), 893–903. 10.1007/s00221-015-4524-1

Kilian, J., & Hoos, H. H. (2002). Voice Separation-A Local Optimization Approach. ISMIR. https://www.cs.ubc.ca/~hoos/Publ/KilHoo02.pdf

Krippner, S. (1985). Psychedelic Drugs and Creativity. Journal of Psychoactive Drugs, 17(4), 235–246. 10.1080/02791072.1985.10524328

Krippner, S. (2017). Ecstatic Landscapes: The Manifestation of Psychedelic Art. Journal of Humanistic Psychology, 57(4), 415–435. 10.1177/0022167816671579

Lewis-Healey, E., Pallavicini, C., Cavanna, F., D’Amelio, T., De La Fuente, L. A., Copa, D., Müller, S., Bruno, N., Tagliazucchi, E., & Bekinschtein, T. (2026). Time-resolved Neural and Experience Dynamics of Medium-and High-dose N, N-Dimethyltryptamine (DMT). Journal of Cognitive Neuroscience, 38(6), 1244–1263.

Loui, P. (2018). Rapid and flexible creativity in musical improvisation: Review and a model. Annals of the New York Academy of Sciences, 1423(1), 138–145. 10.1111/nyas.13628

Marion, G., Gao, F., Gold, B. P., Di Liberto, G. M., & Shamma, S. (2025). IDyOMpy: A new Python-based model for the statistical analysis of musical expectations. Journal of Neuroscience Methods, 415, 110347. 10.1016/j.jneumeth.2024.110347

Mesz, B., Trevisan, M. A., & Sigman, M. (2011). The Taste of Music. Perception, 40(2), 209–219. 10.1068/p6801

Moses, B., Doss, M. K., & Tagliazucchi, E. (2026). A critical review of brain entropy as a biomarker of the psychedelic state. Neuroscience & Biobehavioral Reviews, 186, 106720. 10.1016/j.neubiorev.2026.106720

Muller, S., Cavanna, F., de la Fuente, L. A., Bruno, N., D’Amelio, T. A., Pallavicini, C., & Tagliazucchi, E. (2025a). Psilocybin-induced modulation of visual salience processing. Neuroscience of Consciousness, 2025(1), niaf060.

Muller, S., Cavanna, F., de la Fuente, L., Bruno, N., D’Amelio, T. A., Pallavicini, C., & Tagliazucchi, E. (2025b). Acute effects of psilocybin on the dynamics of gaze fixations during visual aesthetic perception. Scientific Reports, 15(1), 24763. 10.1038/s41598-025-10206-8

Muthukumaraswamy, S. D., Forsyth, A., & Lumley, T. (2021). Blinding and expectancy confounds in psychedelic randomized controlled trials. Expert Review of Clinical Pharmacology, 14(9), 1133–1152. 10.1080/17512433.2021.1933434

O’Callaghan, C., Hubik, D. J., Dwyer, J., Williams, M., & Ross, M. (2020). Experience of music used with psychedelic therapy: A rapid review and implications. Journal of Music Therapy, 57(3), 282–314.

Ollen, J. E. (2006). A criterion-related validity test of selected indicators of musical sophistication using expert ratings [The Ohio State University]. https://etd.ohiolink.edu/acprod/odb_etd/etd/r/1501/10?clear=10&p10_accession_num=osu1161705351

Pallavicini, C., Cavanna, F., Zamberlan, F., De La Fuente, L. A., Ilksoy, Y., Perl, Y. S., Arias, M., Romero, C., Carhart-Harris, R., Timmermann, C., & Tagliazucchi, E. (2021). Neural and subjective effects of inhaled N,N-dimethyltryptamine in natural settings. Journal of Psychopharmacology, 35(4), 406–420. 10.1177/0269881120981384

Palmer, C. (1996). On the assignment of structure in music performance. Music Perception, 14(1), 23–56.

Passie, T., Seifert, J., Schneider, U., & Emrich, H. M. (2002). The pharmacology of psilocybin. Addiction Biology, 7(4), 357–364. 10.1080/1355621021000005937

Pearce, M. T. (2015). The construction and evaluation of statistical models of melodic structure in music perception and composition [PhD Thesis, City University London]. https://openaccess.city.ac.uk/id/eprint/8459/

Pedregosa, F., Varoquaux, G., Gramfort, A., Michel, V., Thirion, B., Grisel, O., Blondel, M., Prettenhofer, P., Weiss, R., & Dubourg, V. (2011). Scikit-learn: Machine learning in Python. The Journal of Machine Learning Research, 12, 2825–2830.

Raffel, C., & Ellis, D. P. (2014). Intuitive analysis, creation and manipulation of MIDI data with pretty_midi. 15th International Society for Music Information Retrieval Conference Late Breaking and Demo Papers, 84–93.

Repp, B. H. (1999). Control of Expressive and Metronomic Timing in Pianists. Journal of Motor Behavior, 31(2), 145–164. 10.1080/00222899909600985

Repp, B. H. (2010). Sensorimotor synchronization and perception of timing: Effects of music training and task experience. Human Movement Science, 29(2), 200–213.

Ruff, C. C., & Huettel, S. A. (2014). Experimental methods in cognitive neuroscience. In Neuroeconomics (pp. 77–108). Elsevier. https://www.sciencedirect.com/science/chapter/edited-volume/pii/B9780124160088000061

Schiavio, A., & Benedek, M. (2020). Dimensions of musical creativity. Frontiers in Neuroscience, 14, 578932.

Scholle, P., Wenke, Š., Nekovářová, T., Zaytseva, Y., Tylš, F., Brunovský, M., Horáček, J., Andrashko, V., Koudelka, V., Viktorinová, M., Viktorin, V., Hájková, K., Kuchař, M., & Páleníček, T. (2026). The effects of psilocybin on time perception in humans: A comparative analysis of subjective and objective measures.

Shannon, C. E. (1948). A mathematical theory of communication. The Bell System Technical Journal, 27(3), 379–423. 10.1002/j.1538-7305.1948.tb01338.x

Stoliker, D., Novelli, L., Khajehnejad, M., Biabani, M., Greaves, M. D., Barta, T., Williams, M., Chopra, S., Bazin, O., Simonsson, O., Chambers, R., Barrett, F. S., Deco, G., Preller, K. H., Carhart-Harris, R. L., Seth, A. K., Sundram, S., Egan, G. F., & Razi, A. (2026). Psychedelics align brain activity with context. Nature, 656(8129), 936–947. 10.1038/s41586-026-10910-z

Szigeti, B., Kartner, L., Blemings, A., Rosas, F., Feilding, A., Nutt, D. J., Carhart-Harris, R. L., & Erritzoe, D. (2021). Self-blinding citizen science to explore psychedelic microdosing. eLife, 10, e62878. 10.7554/eLife.62878

Tagliazucchi, E. (2022). Language as a Window Into the Altered State of Consciousness Elicited by Psychedelic Drugs. Frontiers in Pharmacology, 13, 812227. 10.3389/fphar.2022.812227

Trainor, L. J., Marie, C., Bruce, I. C., & Bidelman, G. M. (2014). Explaining the high voice superiority effect in polyphonic music: Evidence from cortical evoked potentials and peripheral auditory models. *Hearing Research*, Music: A Window into the Hearing Brain, 308, 60–70. 10.1016/j.heares.2013.07.014

Uitdenbogerd, A. L., & Zobel, J. (1998). Manipulation of music for melody matching. Proceedings of the Sixth ACM International Conference on Multimedia, MULTIMEDIA *’*98, 235–240. 10.1145/290747.290776

Vallat, R. (2018). Pingouin: Statistics in Python. J. Open Source Softw., 3(31), 1026.

Volmat, R., & Robert, R. (1960). Premières peintures obtenues chez un artiste sous l’action d’un nouvel hallucinogène: La Psilocybine. Aesculape, 43(5), 27–38.

Vuust, P., Gebauer, L. K., & Witek, M. A. G. (2014). Neural Underpinnings of Music: The Polyrhythmic Brain. In H. Merchant & V. de Lafuente (Eds.), Neurobiology of Interval Timing (pp. 339–356). Springer. 10.1007/978-1-4939-1782-2_18

Wang, J.-Y., Kuo, Y.-C., & Su, L. (2025). Improving Motif Discovery of Symbolic Polyphonic Music with Motif Note Identification. Transactions of the International Society for Music Information Retrieval, 8(1). 10.5334/tismir.250

Wittmann, M., Carter, O., Hasler, F., Cahn, B. R., Grimberg, U., Spring, P., Hell, D., Flohr, H., & Vollenweider, F. X. (2007). Effects of psilocybin on time perception and temporal control of behaviour in humans. Journal of Psychopharmacology, 21(1), 50–64. 10.1177/0269881106065859

Yanakieva, S., Polychroni, N., Family, N., Williams, L. T. J., Luke, D. P., & Terhune, D. B. (2019). The effects of microdose LSD on time perception: A randomised, double-blind, placebo-controlled trial. Psychopharmacology, 236(4), 1159–1170. 10.1007/s00213-018-5119-x

