## Supplementary_Material for "Psilocybin dose and musical expertise differentially shape spontaneous musical improvisation"

### *Selection of IDyOM model parameters*

To determine the optimal context window for the IDyOM models, we analyzed the learning curves of both Information Content (IC) and Model Entropy across varying maximum orders for the interval viewpoint (Supplementary Figure S1). The evaluation revealed a clear elbow point at order 8, where both metrics rapidly decrease and reach a plateau. Extending the historical context beyond 8 events results in negligible changes in predictive performance or uncertainty reduction, confirming that an order of 8 captures the essential sequential structure of the data while optimizing computational efficiency. The model's predictive outcomes remained invariant across the different quantization levels tested ($q = 3, 6, 12, 24$ and $48$).

To select the optimal quantization parameter ($q$) for the length viewpoint, we evaluated the trade-off between representational complexity (alphabet size) and model stability (percentage of saturated events). As shown in the complexity-quality trade-off analysis (Supplementary Figure S2a), $q = 6$ represents the optimal inflection point. It maintains a low percentage of saturated events (~6.5%) with a moderate alphabet size (~240–250), effectively avoiding the sharp increase in saturated events observed in finer quantizations (such as $q = 12$ or $q = 24$) that share a similar range of complexity without yielding meaningful predictive improvements. To verify that this configuration shares the same optimal context window, we evaluated its learning curves (Supplementary Figure S2b, c); the Model Entropy demonstrated a clear convergence at order 8, maintaining consistency with the sequential context window established for the interval analysis.

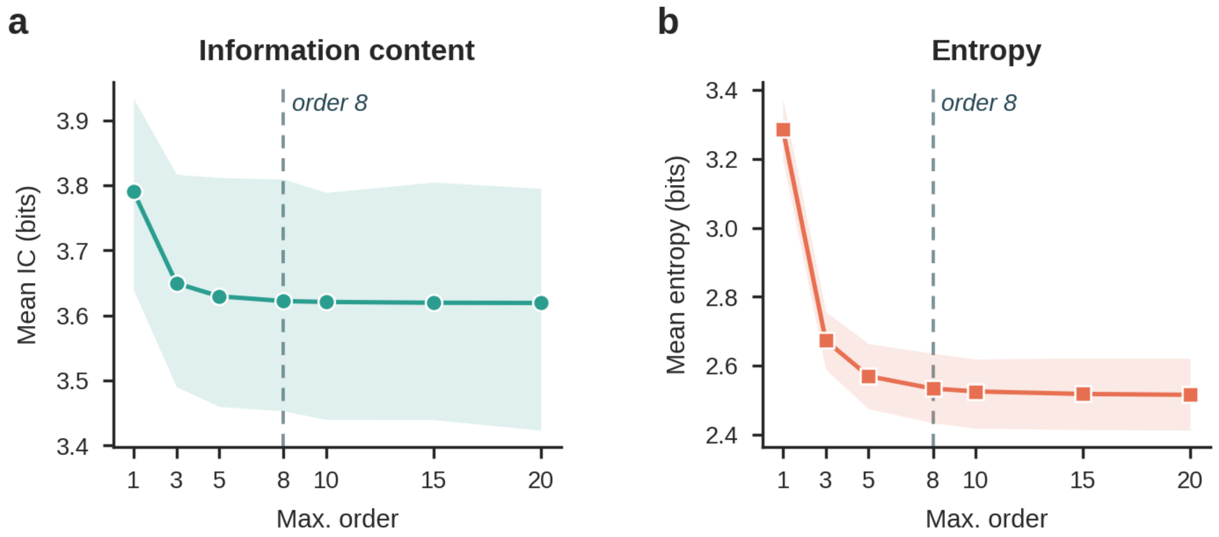


**Supplementary Figure S1. Selection of the maximum model order for the interval viewpoint. (a)** Mean information content (IC) and **(b)** mean model entropy as a function of maximum model order. Both metrics decrease sharply up to order 5 and plateau thereafter; order 8 (dashed line) was selected. Points show the mean across performances (participant × dose condition) and shaded areas the 95% bootstrap confidence interval; saturated events ($IC \geq 50$ bits) were excluded before averaging.

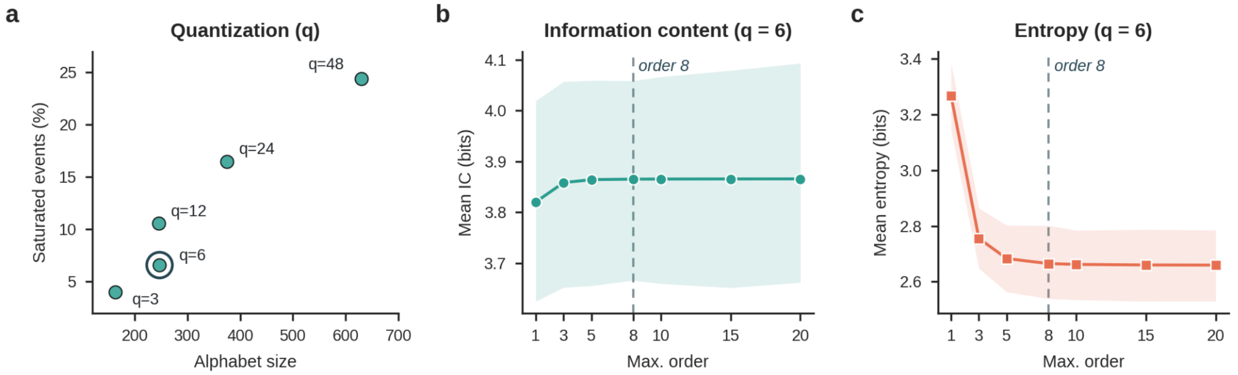


**Supplementary Figure S2. Selection of IDyOM parameters for the length viewpoint. (a)** Complexity–quality trade-off for the quantization parameter (q): alphabet size versus percentage of saturated events for $q = 3, 6, 12, 24$ and $48$; $q = 6$ (circled) keeps a low proportion of saturated events (~6.5%) at a moderate alphabet size. **(b)** Mean information content (IC) and **(c)** mean model entropy as a function of maximum model order for $q = 6$; the dashed line marks order 8. Points show the mean across performances (participant × dose condition) and shaded areas the 95% bootstrap confidence interval; saturated events ($IC \geq 50$ bits) were excluded before averaging.
